# Drug Repurposing in Systemic Sclerosis

**DOI:** 10.64898/2026.12.02.770866

**Authors:** Shuyan Guo, Zhanhao Li, Wen Zhang

## Abstract

**Background:** Drug-induced transcriptional changes can be compared with disease expression signatures to prioritize compounds for repurposing. We assessed how gene-set weighting affects this approach in systemic sclerosis (SSc).

**Methods:** We estimated weights for 43 Hallmark gene sets from five matched drug-response conditions across four studies and evaluated prediction by nested leave-one-study-out cross-validation. We ranked 136 OP3 and 1,802 hematopoietic LINCS compounds by reversal of case–control expression signatures from two SSc blood cohorts. An external transcriptome-wide association study (TWAS) informed post-ranking annotation.

**Results:** Across held-out studies, mean squared error was 1.183 with weighting, 2.328 with unmodified reference profiles, and 1.000 with either scalar shrinkage or zero change. Weighting reduced intercohort rank concordance in both libraries. VS-5584 rose from ninth to first in OP3 and remained in the top five after omission of any single training study.

**Conclusions:** Signature reversal identified candidates for experimental evaluation in SSc. Gene-set weighting changed which compounds were prioritized, with comparator-dependent performance in drug-response prediction.

## Introduction

Systemic sclerosis (SSc) is characterized by immune dysregulation, vasculopathy, and fibrosis. Disease manifestations vary across organs, complicating the interpretation of peripheral blood expression signatures. The SENSCIS trial, for example, assessed lung-function decline in SSc-associated interstitial lung disease [1]. The relationship between transcriptional reversal in blood and organ-specific therapeutic response remains to be established.

Connectivity mapping uses gene-expression signatures to compare drug perturbations with disease states. In drug repurposing, a drug-induced signature that opposes a disease signature can identify a candidate for follow-up [2–5]. Reference libraries make it possible to screen many compounds, although cell type, stimulation, dose, and exposure duration can differ from the settings in which patient responses are measured. Gene sets provide shared features for comparing profiles across assays [6, 7]. Open Problems Perturbation Prediction (OP3) provides drug-response data in primary blood-cell contexts. The Library of Integrated Network-Based Cellular Signatures (LINCS) and broader single-cell perturbation compendia cover additional cell systems [3, 8, 9].

Peripheral blood mononuclear cells (PBMCs) provide a basis for comparing patient expression profiles with experimental perturbations in primary immune cells. Bulk profiles reflect changes in cell composition and cellular state. Single-cell studies of systemic lupus erythematosus (SLE) show that interferon-related expression varies across immune lineages [10, 11]. SSc profiles also vary across tissues and cell types [12–14]. Donor-level summaries account for dependence among measurements from the same donor [15].

The pilot analyses motivated evaluation of response prediction in studies with measured effects of the same drug. We estimated gene-set weights from matched perturbation profiles and evaluated prediction in held-out studies. We then compared weighted and unweighted compound rankings across two SSc cohorts and quantified sensitivity to training-study omission (Figure 1). An external TWAS provided susceptibility estimates for interpretation of the Hallmark gene sets and the leading OP3 targets.

**Figure 1:**
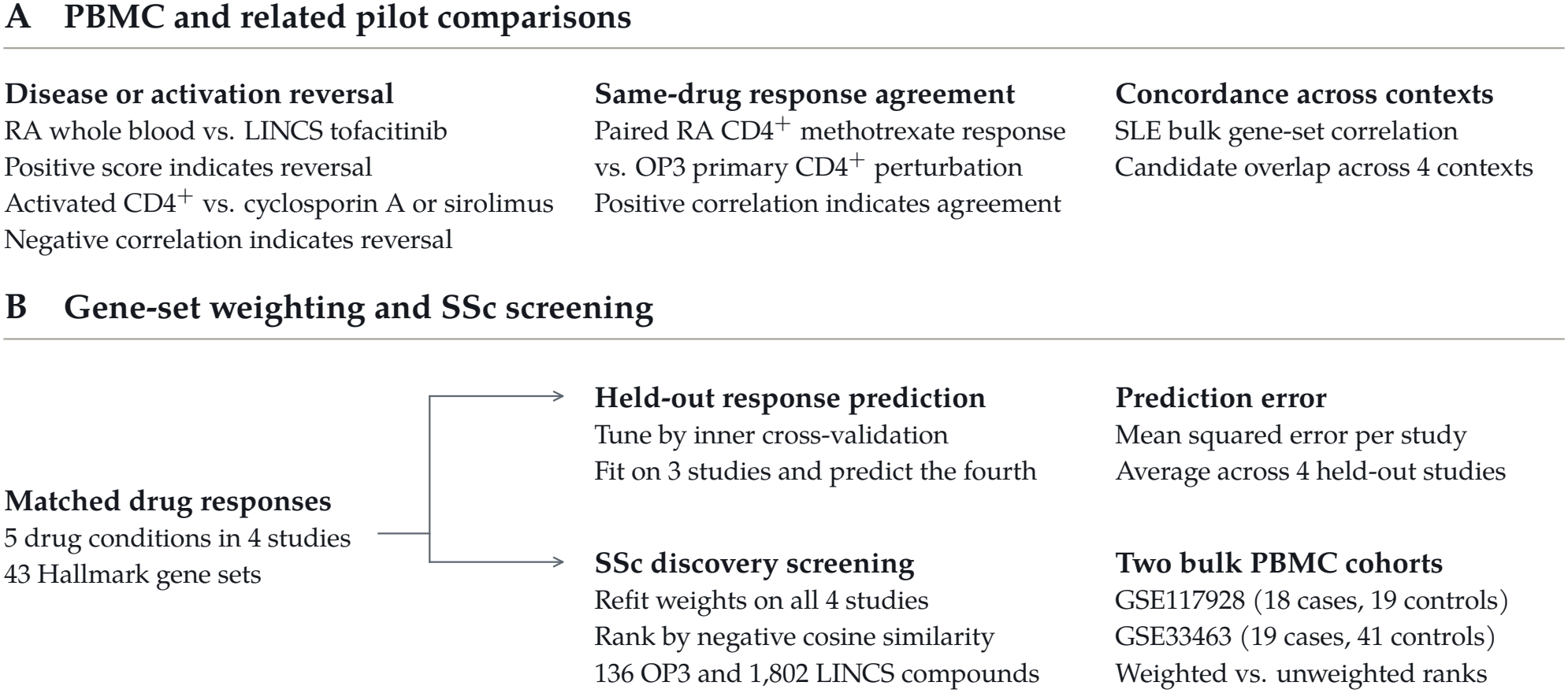
Study design for transcriptomic drug prioritization in SSc. **A**. Pilot comparisons examined signature reversal, agreement with paired patient response to the same drug, and consistency across cellular contexts. **B**. Five matched drug conditions across four studies were represented by 43 Hallmark gene sets. Nested leave-one-study-out cross-validation assessed drug-response prediction. We fitted the final weights on all four studies and ranked compounds from two libraries against two SSc discovery cohorts.

## Methods

### Pilot designs and endpoints

Comparison groups and endpoints were extracted from the PBMC research summary [16]. The pilot analyses drew on 17 Gene Expression Omnibus (GEO) series and a primary-cell reference comprising 146 compounds assayed in three healthy donors [8, 17]. Reference selection considered tissue or immune-cell type, stimulation, dose, and exposure duration. Matching and scoring procedures were documented for a subset of the analyses.

#### Disease-signature reversal

The rheumatoid arthritis (RA) pilot compared a whole-blood case–control signature with LINCS perturbations, including tofacitinib. Positive reversal scores indicated transcriptomic opposition. In a separate analysis, negative correlations between the perturbation profiles of cyclosporin A or sirolimus and the activated CD4^+^ T-cell signature indicated reversal. Retrieval analyses in chronic myeloid leukemia (CML) and acute myeloid leukemia (AML) assessed recovery within the same cellular context. Outcomes were recorded qualitatively [16]. Tofacitinib responses in RA have also been evaluated in synovial tissue [18].

#### Agreement with patient treatment response

The RA pilot compared paired post-treatment minus pretreatment changes in patient CD4^+^ T cells with the OP3 methotrexate perturbation in primary CD4^+^ cells. Positive correlation indicates that the reference perturbation and the measured treatment response move in the same direction. The summary reports a correlation, an interval, and a *q*-value. The interval confidence level, resampling procedure, and multiplicity adjustment are unspecified [16, 19, 20].

#### Consistency across cellular contexts

The SLE pilot measured concordance between bulk gene-set profiles and assessed whether leading compounds overlapped across four cellular backgrounds. We extracted the reported bulk correlation and four-way candidate overlap from the summary [16].

### Transcriptomic inputs

We analyzed aggregate profiles from the SSc Drug Repurposing Agents workflow [21]. Matched reference and measured drug responses informed weight estimation. OP3 and LINCS perturbations and SSc case–control profiles informed reversal scoring. Each profile comprised 43 Hallmark gene-set values derived from a fixed universe of 4,639 genes. Both SSc cohorts served as discovery datasets and had been examined previously.

### Drug-response studies and SSc cohorts

We paired each reference perturbation with the measured response to the same drug in an independent study. Two studies used paired patient samples collected before and after treatment, and two exposed cells from healthy donors to drugs under controlled conditions (Table 1). Cyclosporin A and sirolimus shared donors in GSE129829, so their profiles remained in the same partition during model assessment. The five pairs were condition-level summaries. We gave each of the four studies equal weight in fitting.

**Table 1:** Four drug-response studies used to learn and test the gene-set weights. Each drug’s reference profile was matched to its measured response. Sample counts refer to the original studies.

| GEO accession | Drug | Reference perturbation | Observed expression contrast |
|---|---|---|---|
| GSE12211 [22, 23] | Imatinib | LINCS K562 | Patient CD34<sup>+</sup> cells in chronic myeloid leukemia, day 7 versus pretreatment, 6 paired patients |
| GSE176440 [19, 20] | Methotrexate | OP3 primary CD4<sup>+</sup>, 24 h | Patient CD4<sup>+</sup> T cells in rheumatoid arthritis, month 3 versus pretreatment, 28 paired patients |
| GSE129829 [24, 25] | Cyclosporin A, sirolimus | LINCS Jurkat | Activated primary CD4<sup>+</sup> T cells, each drug versus vehicle, 3 healthy donors |
| GSE159094 [26, 27] | Dexamethasone | LINCS THP-1 | Interferon (IFN)-stimulated PBMCs, dexamethasone plus IFN versus IFN, 4 healthy donors |

Both SSc cohorts profiled bulk PBMCs. The age-adjusted comparison in GSE117928 included 18 cases, 19 controls, and 4,276 measured genes from the fixed universe [28, 29]. GSE33463 contributed 19 SSc cases without pulmonary hypertension, 41 controls, and 4,588 measured genes. Its comparison used no covariate adjustment [30, 31]. In each cohort, the supplied profile was derived from case-minus-control expression changes estimated by ordinary least squares on the deposited transformed expression values.

### Gene-set summaries and candidate libraries

The profiles summarized expression changes across 43 Hallmark gene sets [7, 21]. Each set contained 21 to 163 genes within the fixed 4,639-gene universe, with a median of 67. For profiles with continuous effects, the workflow converted the effect *e*_*j*_ of each of *G* measured genes to a centered fractional rank

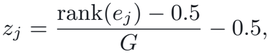

with average ranks for ties. For gene set *H*_*k*_ and measured gene universe *U*, the unscaled value *u*_*k*_ and normalized value *v*_*k*_ are

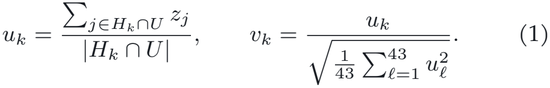

All-zero profiles remained zero. The disease profiles used the measured genes within the fixed universe for each cohort. Correlations across the 43 gene sets are descriptive because many gene sets share genes.

The balanced OP3 library comprised the 136 compounds profiled in all four cellular backgrounds (B cells, myeloid cells, CD4^+^ T cells, and whole PBMCs) [8, 21]. For each compound, we used the median value of each Hallmark set across backgrounds and normalized the resulting 43-component perturbation profile to unit root mean square. The same compound profiles were compared with the two SSc cohort signatures.

LINCS provided lists of upregulated and downregulated genes by perturbation condition. After resolving 34 identifiers with missing dose suffixes, the workflow excluded genes listed in both directions and retained conditions with at least 50 genes in each direction within the shared universe. It assigned average ranks to three tied groups (downregulated, unlisted, and upregulated). For each drug and cell type, it took gene-set-wise medians across conditions and normalized the profile. It then took medians across cell types and normalized again. The resulting hematopoietic library comprised 1,802 compounds [3, 21].

We used the normalized profiles and gene-set membership matrix supplied by the workflow. The matched drug-response profiles and cohort-specific SSc profiles are shown in Figures 2 and 3, respectively.

**Figure 2:**
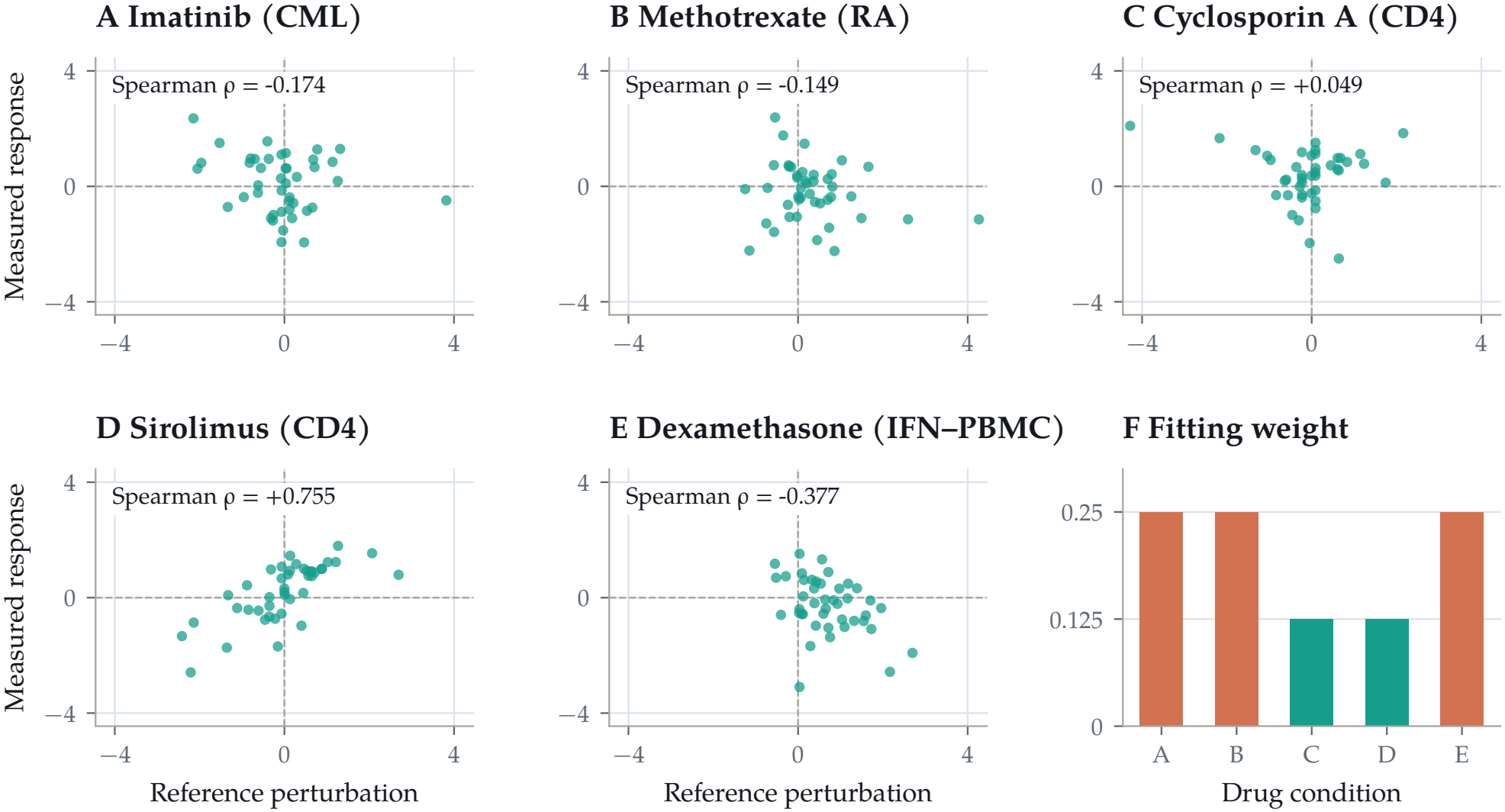
Matched reference and measured drug-response profiles. **A–E**. Each point represents one of 43 Hallmark gene sets. Coordinates are the normalized values in the reference perturbation and measured response to the same drug. Each panel reports Spearman’s *ρ* across gene sets. **F**. Weights assigned to the matched conditions during model fitting. The two CD4^+^ conditions from one study share that study’s total weight.

**Figure 3:**
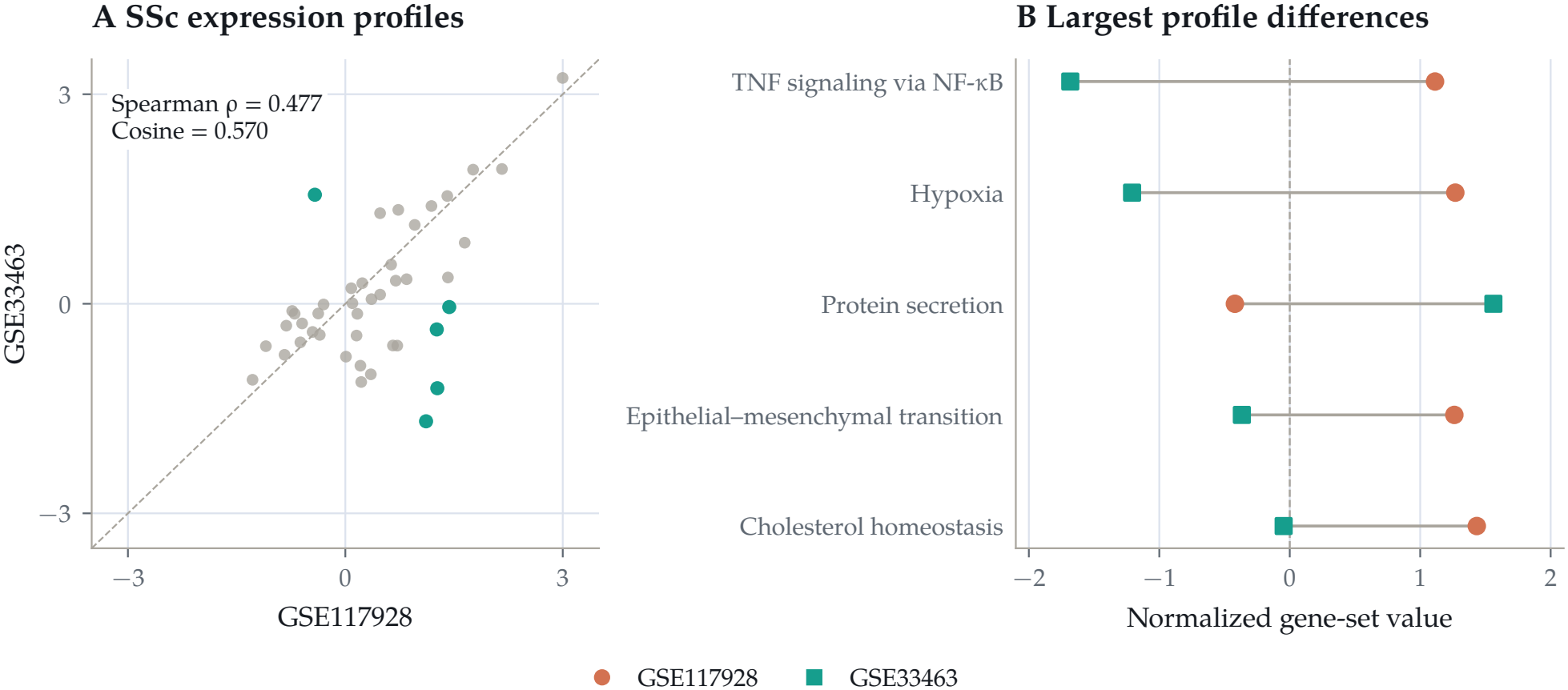
Case–control gene-set profiles in SSc. **A**. Each point represents one of 43 Hallmark gene sets. The dashed diagonal indicates identical normalized values. **B**. Paired values for the five gene sets highlighted in panel A, selected by the largest absolute differences between cohorts.

### Predicting drug responses in held-out studies

Let *x*_*ik*_ be the reference perturbation and *y*_*ik*_ the observed response for drug condition *i* in module *k*. If condition *i* belongs to study *s*(*i*), with *n*_*s*(*i*)_ conditions and *S* training studies, its weight is *a*_*i*_ = 1*/*(*Sn*_*s*(*i*)_). The module-specific coefficient solves

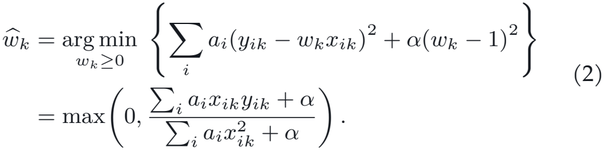

The diagonal model applies an independent nonnegative scaling factor to each gene set. The penalty centers each weight at 1, which preserves the reference value.

We evaluated prediction with nested leave-one-study-out cross-validation [32]. In each outer fold, we held out one study and used the remaining three to select *α* from {0.01, 0.1, 1, 10, 100, 10^6^}. For each candidate value, we held out each of those three studies in turn and computed the mean squared prediction error (MSE). We selected the value with the lowest error, breaking exact ties in favor of stronger regularization. We then refitted the model on the three training studies and compared its predictions with measured responses in the outer held-out study.

Squared errors were averaged across gene sets and drug conditions within each test study. The four study-level errors were then weighted equally. Comparators comprised unmodified reference profiles, profiles rescaled by a single nonnegative coefficient estimated on the same training studies, and zero-change predictions. To obtain the final screening weights, we selected the regularization strength by cross-validation and fitted the model on all four studies.

### Transcriptomic reversal and cross-cohort ranking

For each library, we scored every compound against each SSc cohort separately. Let *P*_*j*_ denote the 43-component perturbation profile for compound *j* and *D*_*c*_ the case–control expression profile for cohort *c*. We applied the drug-response weights 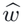 elementwise to *P*_*j*_ and calculated reversal as the negative cosine similarity

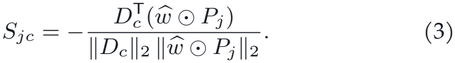

Larger positive scores indicate stronger opposition to the disease profile. The unweighted screen used the same calculation with *P*_*j*_. Within each library and cohort, we ranked compounds by descending score and assigned equal scores the best shared rank. To obtain a combined rank, we sorted compounds by the larger of their two cohort ranks, in ascending order. This rule prioritizes compounds whose lower-performing cohort also ranks them highly. We resolved ties by the GSE117928 rank and then by compound name in lexicographic order. We applied the same rule to the unweighted screen. For each library, we computed Spearman’s *ρ* between the cohort rankings and compared the combined top-five lists across scoring methods.

To assess sensitivity to training-study selection, we omitted each drug-response study in turn, reselected the regularization strength, and refitted the model on the remaining three studies. We then rescored both libraries against the same SSc profiles and recorded the ranks and top-five retention of compounds prioritized by the full model.

### Biological annotation and reproducibility

We decomposed Equation (3) into additive gene-set terms. Each term was the negative product of the disease and weighted drug values for that set divided by the full-vector denominator. After ranking, we annotated leading candidates using compound-specific findings and related mechanistic evidence from curated records and primary publications. Computation and visualization used Python 3.13.11, NumPy 2.5.2, pandas 3.0.1, SciPy 1.17.1, and Matplotlib 3.10.8.

We summarized positive score contributions for the five highest-ranked OP3 compounds in a Sankey diagram following the layout of Zhang et al. [33]. For each cohort–compound pair, we displayed the three largest positive terms and pooled the remainder.

### TWAS-based annotation of SSc susceptibility

We extracted significant gene–context pairs from Supplementary Data 9 of Ishikawa et al. [34]. The FUSION analysis used a Japanese SSc genome-wide association study (1,428 cases and 112,599 controls) and expression prediction models from GTEx v7 and a Japanese leukocyte reference. All pairs met the Bonferroni threshold specified in the source methods (0.05*/*279,331). For visualization, we selected the tissue or cell type with the smallest *P* value for each gene and retained its signed *Z* statistic.

After ranking, we mapped TWAS-associated genes by case-insensitive symbol to the complete definitions of the 43 Hallmark sets [7, 35]. Restricting these definitions to the 4,639-gene universe reproduced the screening membership matrix. The target comparison included class I PI3K isoforms and mTOR for the three dual inhibitors, and JAK1 for filgotinib [36–39]. The perhexiline entry retained the CPT1 pharmacological annotation at the enzyme level, based on activity assays in rat tissue [40].

## Results

### Signature reversal and response agreement in the pilot experiments

Tofacitinib ranked sixth among 97 compounds in the RA whole-blood screen (reversal score 0.1359). Correlations with the activated CD4^+^ T-cell signature were −0.535 for cyclosporin A and −0.365 for sirolimus. Qualitative CML and AML retrieval results indicated partial recovery within the same cellular context and weaker recovery across contexts [16].

In the paired RA analysis, the patient methotrexate response showed near-zero agreement with the OP3 primary CD4^+^ reference (*ρ* = −0.0015, reported interval [−0.0257, 0.0230], *q* = 0.685). The SLE analysis reported a bulk gene-set correlation of 0.6368. No compound appeared on the candidate lists for all four cellular backgrounds [16].

### Concordance of matched drug-response profiles

Agreement between reference and measured responses varied across the five drug conditions (Figure 2A–E). Spearman correlations across the 43 Hallmark gene sets were −0.174 for imatinib, −0.149 for methotrexate, 0.049 for cyclosporin A, 0.755 for sirolimus, and −0.377 for dexamethasone. Here the cyclosporin A and sirolimus correlations compare reference and observed drug responses. The pilot correlations quantified reversal of T-cell activation. The two CD4^+^ conditions each contributed 1*/*8 of the total fitting weight, and the other three studies contributed 1*/*4 each through a single condition (Figure 2F).

### Concordance of SSc case–control profiles

Across 43 gene sets, the SSc case–control profiles had a Spearman correlation of 0.477 and a cosine similarity of 0.570. Signs agreed in 30 gene sets (Figure 3). Among the largest differences, TNF signaling via NF-*κ*B and hypoxia had positive values in GSE117928 and negative values in GSE33463. Protein secretion showed the opposite pattern. We scored compounds separately against the two profiles.

### Prediction of held-out drug responses

Cross-validation selected *α* = 0.1 in the full fit and in each outer training fold. Across the four held-out studies, mean squared error was 2.3281 for unchanged reference profiles, 1.1832 for gene-set weighting, and 1.0000 for both scalar shrinkage and zero change (Figure 4A). The fitted scalar was zero in every fold. Gene-set weighting reduced error relative to the unchanged reference in all four studies and outperformed the zero-change predictor in the activated CD4^+^ T-cell study (GSE129829) only.

**Figure 4:**
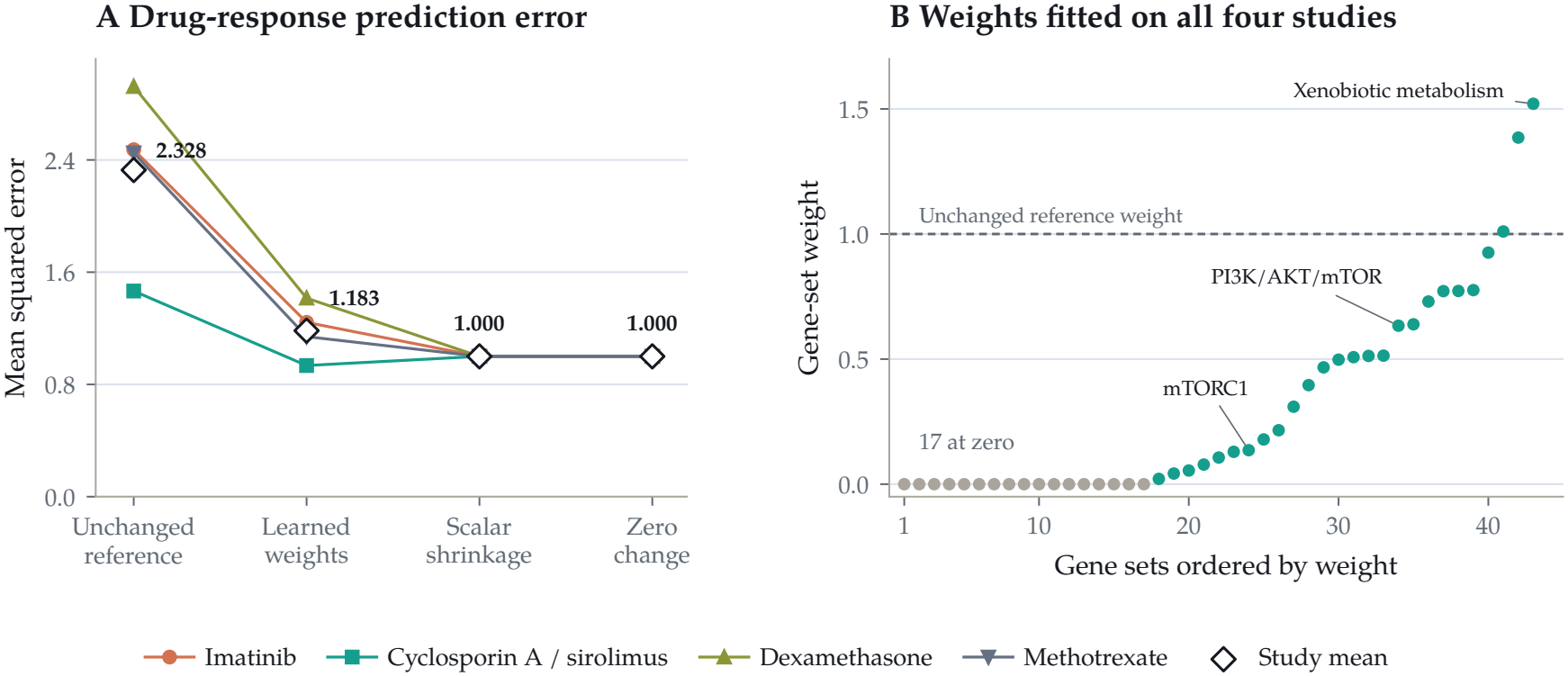
Drug-response prediction and fitted gene-set weights. **A**. Each line shows prediction errors for a drug-response study held out from tuning and fitting (Table 1). Errors are averaged across gene sets and conditions within each study. Open diamonds indicate the mean across the four studies. **B**. Weights for the 43 Hallmark gene sets fitted on all four drug-response studies. The dashed line marks a weight of 1, which preserves the reference value.

The weights fitted on all four studies ranged from 0 to 1.521. Seventeen were zero, and three exceeded 1 (Figure 4B). The three largest weights were for xenobiotic metabolism (1.521), mitotic spindle (1.385), and fatty acid metabolism (1.010). The PI3K/AKT/mTOR and mTORC1 signaling weights were 0.633 and 0.136, respectively. The TGF-*β* signaling weight was zero.

### Compound prioritization in SSc

The two libraries contributed 1,938 entries and 3,876 compound–cohort pairs. After weighting, Spearman’s *ρ* between cohort rankings fell from 0.846 to 0.566 in OP3 and from 0.659 to 0.533 in LINCS (Figure 5). PF-04691502 and dactolisib appeared in both the weighted and unweighted combined OP3 top-five lists. The corresponding LINCS lists had no overlap.

**Figure 5:**
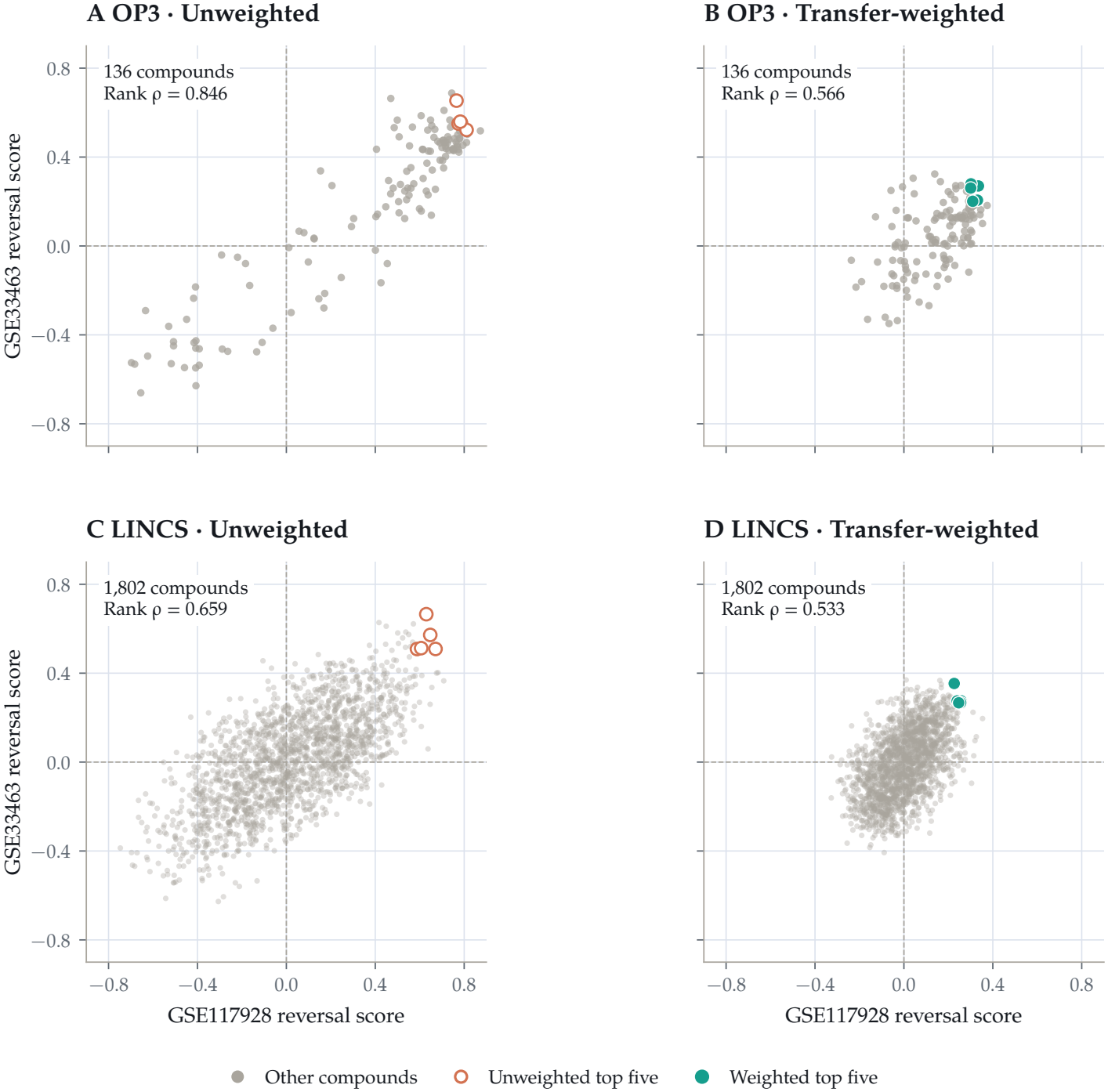
Cross-cohort reversal scores in two perturbation libraries. **A–B**. OP3 balanced, 136 compounds. **C–D**. LINCS hematopoietic, 1,802 compounds. Each point represents a compound. Both axes show negative cosine similarity, with larger values indicating stronger transcriptomic opposition. Open orange circles mark the unweighted top five, and filled teal circles mark the weighted top five. Spearman’s *ρ* summarizes agreement between the two full-library cohort ranks.

VS-5584 led the weighted OP3 ranking with reversal scores of 0.3354 in GSE117928 and 0.2700 in GSE33463, corresponding to cohort ranks of 5 and 7. PF-04691502 ranked fourth in GSE33463 and sixteenth in GSE117928, yielding a poorer-cohort rank of 16 compared with 7 for VS-5584. The unweighted VS-5584 ranks were 2 and 22, placing it ninth in the unweighted combined ranking (Table 2). Filgotinib moved from fifteenth to third, and dactolisib moved from third to fourth. GSK-1059615 led the weighted LINCS ranking, with cohort ranks of 16 and 38.

**Table 2:** Five highest-ranked compounds per library after module weighting. Each cohort pair is ordered GSE117928, GSE33463. The unweighted combined rank uses the same aggregation and tie-breaking rules as the weighted screen.

| Weighted combined | Compound | Weighted cohort ranks | Unweighted cohort ranks | Unweighted combined |
|---|---|---|---|---|
| *OP3 balanced (136 compounds)* |  |  |  |  |
| 1 | VS-5584 | 5, 7 | 2, 22 | 9 |
| 2 | PF-04691502 | 16, 4 | 6, 11 | 2 |
| 3 | Filgotinib (GLPG0634) | 6, 19 | 10, 28 | 15 |
| 4 | Dactolisib (BEZ235) | 19, 9 | 12, 12 | 3 |
| 5 | Perhexiline | 10, 21 | 9, 27 | 13 |
| *LINCS hematopoietic (1,802 compounds)* |  |  |  |  |
| 1 | GSK-1059615 | 16, 38 | 139, 146 | 58 |
| 2 | Amitifadine | 28, 39 | 296, 360 | 181 |
| 3 | Navitoclax | 39, 3 | 926, 1,147 | 928 |
| 4 | Nikethamide | 18, 50 | 1,315, 590 | 1,134 |
| 5 | GDC-0941 | 23, 53 | 87, 683 | 450 |

### Sensitivity to omission of drug-response studies

Omitting each of the four drug-response studies produced 7,752 new library-entry ranks (Figure 6). The OP3 shortlist retained three of its five compounds when the CML, activated CD4^+^, or interferon-stimulated PBMC study was omitted, and two when the RA study was omitted. Across those four omissions, VS-5584 ranked 1, 1, 1, and 4. The corresponding ranks were 4, 5, 13, and 7 for filgotinib and 11, 7, 5, and 2 for dactolisib.

**Figure 6:**
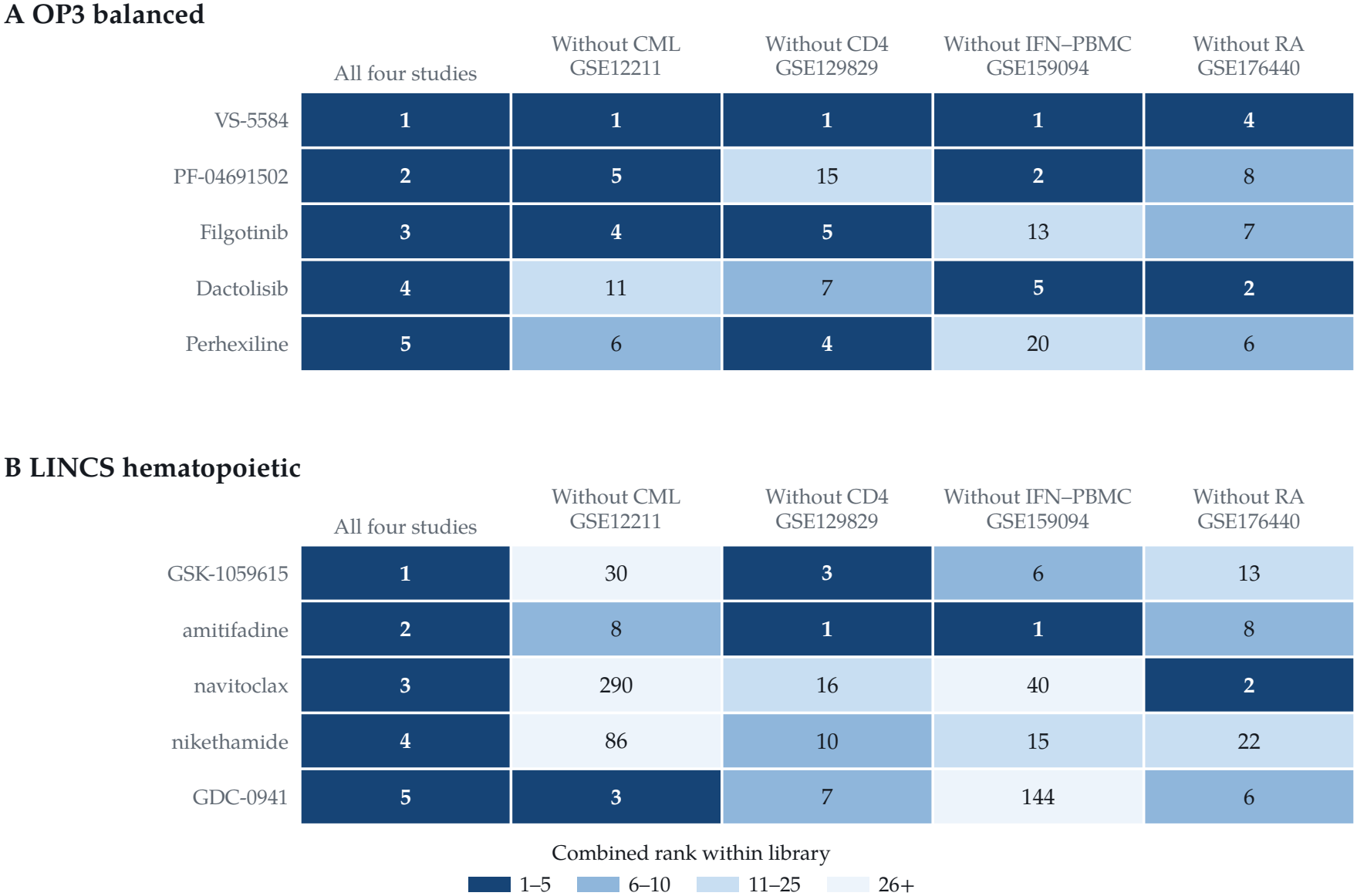
Compound ranks after leaving out one drug-response study. **A**. OP3 balanced. B. LINCS hematopoietic. Rows show the top five compounds from the model fitted on all four studies. The first column gives those combined ranks. Each other column gives the ranks after omitting the indicated study, retuning and refitting on the remaining three, and reranking the library with the same SSc disease profiles. Darker blue indicates smaller ranks and higher priority.

The LINCS shortlist retained one compound after omission of GSE12211, GSE159094, or GSE176440, and two after omission of GSE129829. GSK-1059615 ranged from third to thirtieth across the four refits.

### Cohort-specific Hallmark contributions in OP3

Among the five compounds in the combined OP3 shortlist, xenobiotic metabolism and oxidative phosphorylation were both among the three largest positive terms for every compound in GSE117928. The UV response down set appeared in four. Hypoxia was the largest positive term for filgotinib (0.0727). In GSE33463, xenobiotic metabolism was the largest positive term for all five compounds (0.1044–0.1258), and fatty acid metabolism was among the three largest for all five. Adipogenesis and protein secretion ranked among the largest contributors for subsets of compounds (Supplementary Figure S1).

Hypoxia increased the reversal score for all five compounds in GSE117928 (+0.0333 to +0.0727) and decreased it for all five in GSE33463 (−0.0692 to −0.0317, Figure 7). This sign difference reflects the opposite hypoxia values in the two case–control profiles (Figure 3). For VS-5584, oxidative phosphorylation contributed most in GSE117928 (0.0677), and xenobiotic metabolism contributed most in GSE33463 (0.1067).

**Figure 7:**
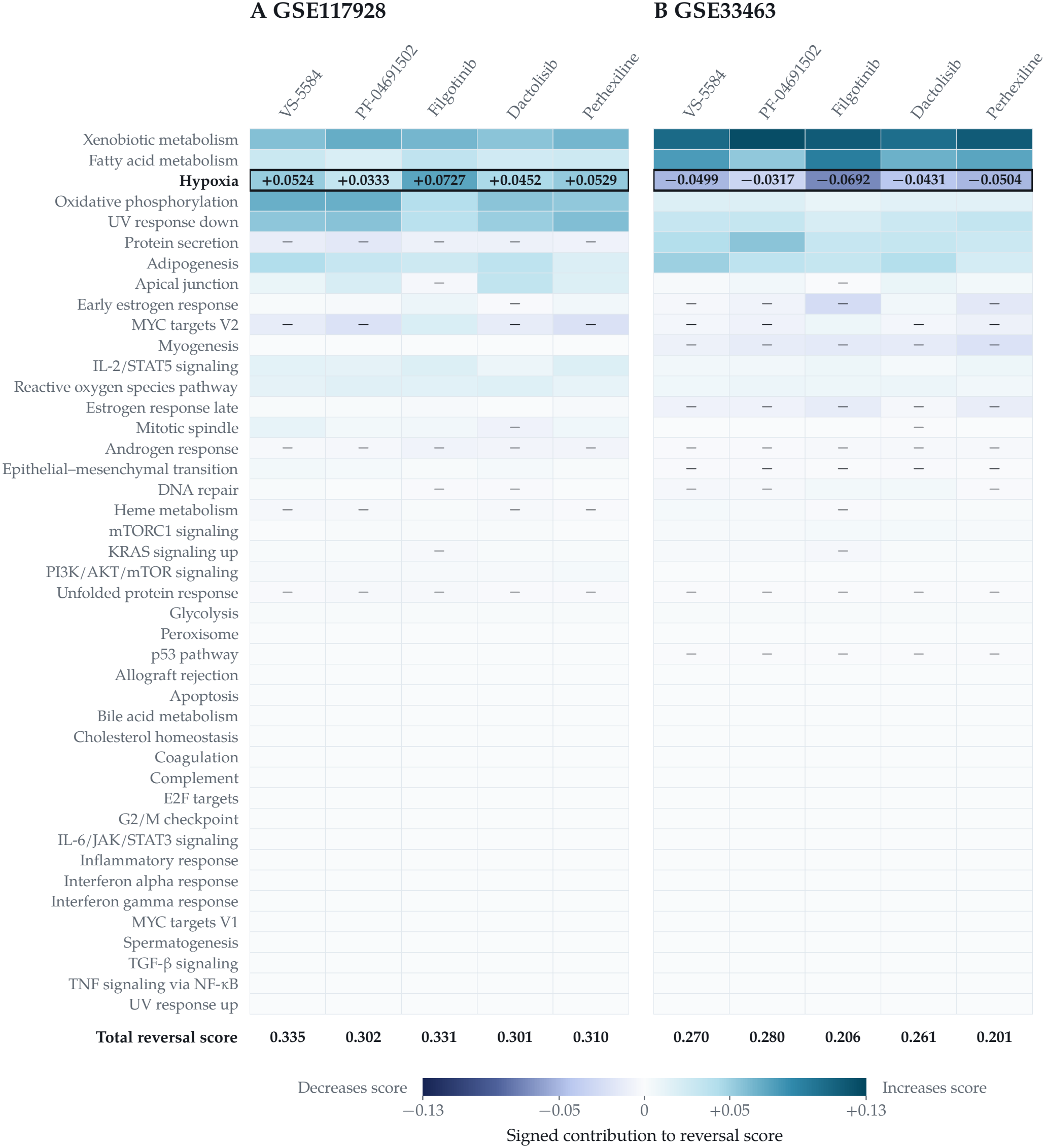
Signed Hallmark contributions to reversal scores for the five leading OP3 compounds. **A**. GSE117928. B. GSE33463. Columns follow the combined weighted OP3 rank. Both panels show all 43 gene sets on the same signed color scale, ordered by the largest absolute contribution across the ten cohort–compound pairs. Positive terms increase the reversal score. Minus signs identify negative terms. The outlined hypoxia row shows the signed contribution for every compound and cohort. The sums of the 43 terms are printed below the columns.

### Pharmacological annotation of the OP3 shortlist

A positive Hallmark term indicates opposite directions for that set in the disease and weighted drug profiles. Post-ranking target annotations describe molecular activity characterized in separate pharmacological studies. VS-5584, PF-04691502, and dactolisib have dual PI3K/mTOR inhibitory activity [36–38]. For VS-5584, the Hallmark PI3K/AKT/mTOR term contributed 0.00249 in GSE117928 and 0.00020 in GSE33463, with similarly small terms for dactolisib (Figure 7). Dactolisib reduced fibroblast activation and fibrosis-related outcomes in SSc patient-derived dermal fibroblasts and two mouse models of dermal fibrosis [41]. Filgotinib preferentially inhibits JAK1, and a case report in SSc described improved pain and hand function and reduced radiographic calcinosis burden [39, 42]. Perhexiline was evaluated in pulmonary arterial hypertension smooth-muscle cells using proliferation and glycolysis readouts [43].

### SSc susceptibility associations and Hallmark membership

The external TWAS identified 26 significant gene–context pairs across six genes (Figure 8A and Supplementary Table S1). The smallest *P* value corresponded to a positive association with genetically predicted splenic *PLD4* expression (*Z* = 7.50, *P* = 6.29 *×* 10^−14^). *IRF5* associations were positive in 18 contexts, including transformed fibroblasts and lung. Genetically predicted *GPR132* expression in peripheral blood was inversely associated with SSc susceptibility (*Z* = −5.89, *P* = 3.81 *×* 10^−9^).

**Figure 8:**
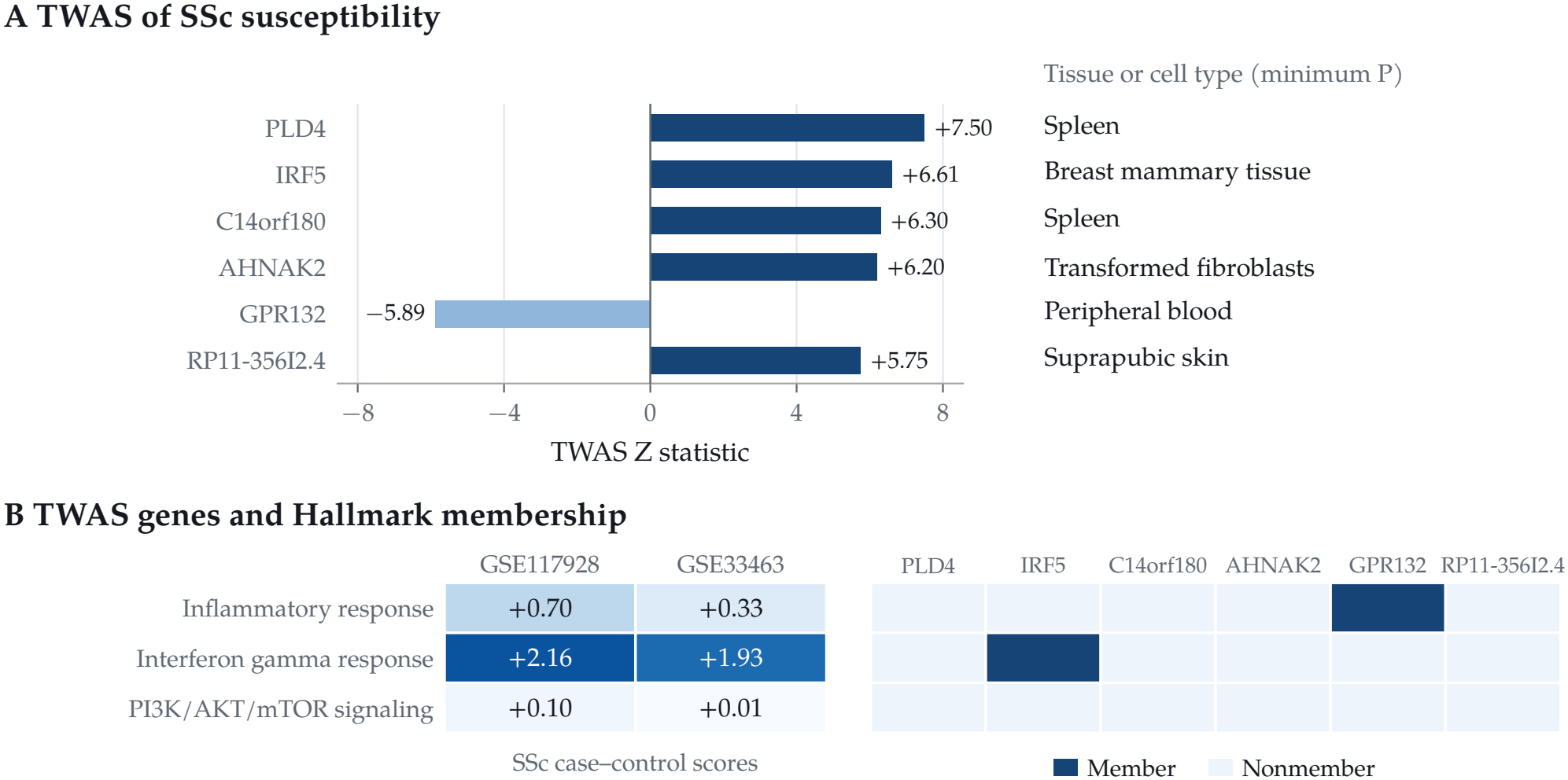
TWAS of SSc susceptibility and Hallmark gene-set membership. **A**. Signed *Z* statistics from Ishikawa et al. [34] for the tissue or cell type with the smallest *P* value for each gene. A positive statistic indicates an association between higher genetically predicted expression and greater SSc susceptibility. **B**. The left matrix displays signed, normalized case–control values. Darker blue denotes larger absolute values. The right matrix indicates membership in the complete Hallmark definitions. Rows include both sets with a TWAS gene match and the PI3K/AKT/mTOR set. The six displayed genes were outside the expression universe used to estimate the case–control values.

*IRF5* mapped to the complete Hallmark interferon gamma response set, and *GPR132* mapped to the inflammatory response set (Figure 8B). Both sets had positive case–control values in both cohorts and received zero fitted weight in the reversal model. All six TWAS-associated genes were outside the 4,639-gene screening universe. The PI3K/AKT/mTOR set had zero matches. None of the six distinct principal targets assigned at gene level across four OP3 compounds matched a significant TWAS gene (Supplementary Table S2).

## Discussion

We prioritized compounds by comparing SSc case–control expression signatures with drug perturbation profiles. The pilot comparisons motivated evaluation of drug-response prediction before applying the weights to the SSc cohorts. In held-out studies, weighting reduced prediction error relative to unmodified library profiles, while the scalar and zero-change comparators achieved lower mean error. Weighting also reduced intercohort rank concordance, although VS-5584 remained in the OP3 top five after each training-study omission.

For each of the five leading OP3 compounds, the weighted hypoxia value was negative and fixed across cohorts. The case–control value was +1.27 in GSE117928 and −1.21 in GSE33463, making the negative-product term positive in GSE117928 and negative in GSE33463 (Figure 7). Combined OP3 ranks favor a better rank in the poorer-performing cohort using all 43 terms, so a leading compound can have a negative hypoxia contribution in one cohort.

Dactolisib has been evaluated in SSc dermal fibroblasts [41]. For both dactolisib and VS-5584, the PI3K/AKT/mTOR gene set contributed little to the reversal score (Figure 7). Assessing target engagement would require pathway measurements in disease-relevant systems. The external TWAS provided susceptibility context for two Hallmark sets, and the associated genes were outside the expression universe used for scoring (Figure 8).

Generalizability is limited by the small, heterogeneous set of drug-response studies and the retrospective bulk-PBMC profiles from two discovery cohorts. Paired patient contrasts may reflect time effects and co-interventions, and case–control contrasts may reflect differences in cell composition. Overlap among Hallmark sets limits interpretation of individual score contributions. Independent cohorts and disease-relevant perturbation assays are needed to assess whether high-ranking compounds reverse expression changes beyond these discovery datasets.

## Conclusions

Hallmark gene-set weighting changed compound priorities in SSc. VS-5584 remained among the five highest-ranked OP3 compounds after omission of any single training study. Performance relative to the zero-change comparator and reduced intercohort concordance limit inference about the general advantage of weighting. The rankings support independent evaluation in disease-relevant systems.

## Data and code availability

The SSc Drug Repurposing Agents workflow provides the Hallmark profiles and analysis code [21]. The Methods specify GEO accessions for the drug-response and SSc cohorts. Accompanying materials include plotting code, figure data, and the reported pilot estimates. Supplementary Table S1 contains the TWAS estimates from Ishikawa et al. [34]. Supplementary Table S2 documents the OP3 target comparison. The gene-by-set mapping for Figure 8 accompanies these tables.

## Ethics and data use

This secondary analysis used aggregate gene-expression profiles derived from existing datasets and involved no new participant recruitment, specimen collection, or access to individual participant records.

## Supplementary material

**Supplementary Figure S1:**
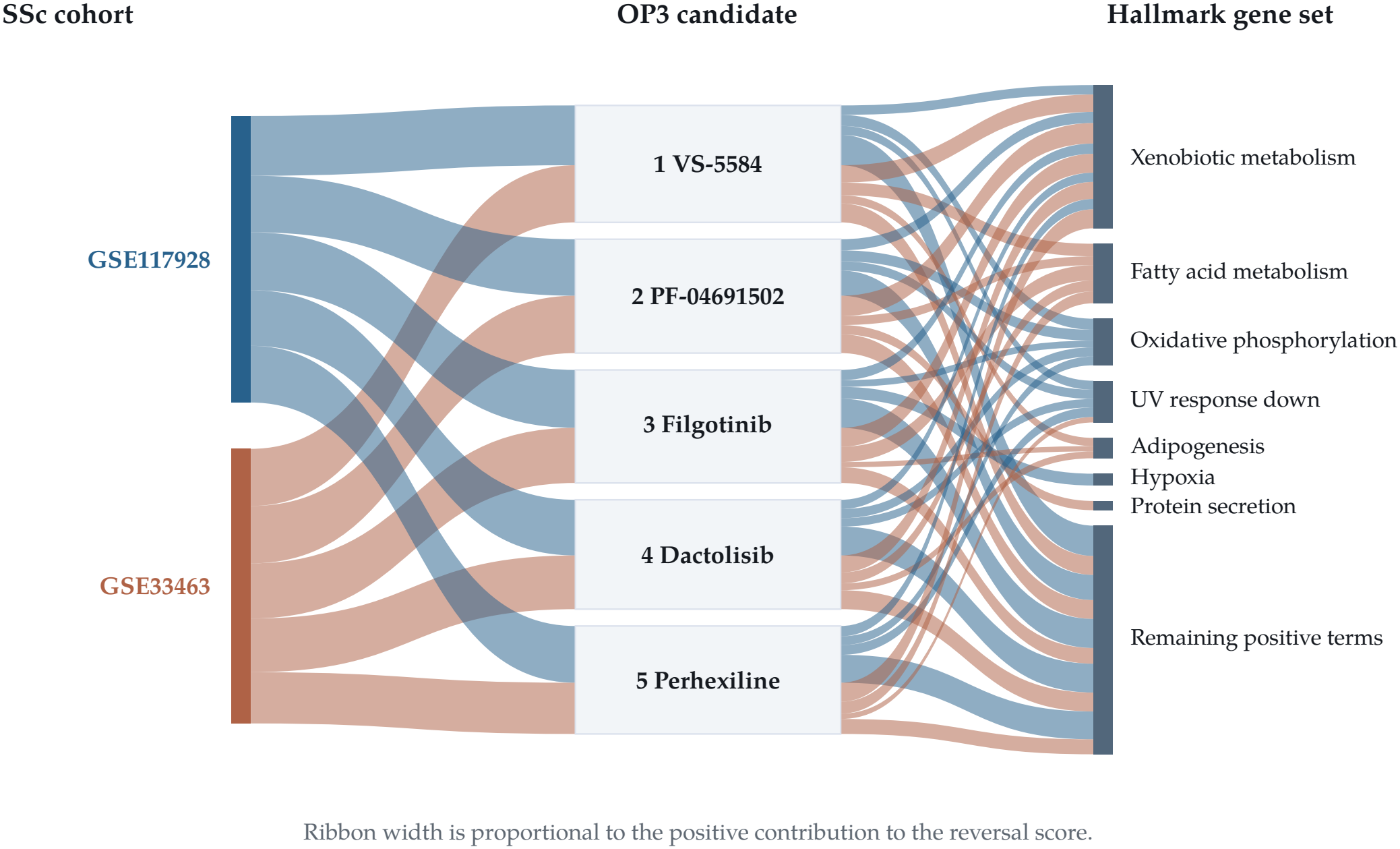
Positive Hallmark contributions to reversal scores for the five leading OP3 compounds. Compounds are ordered by combined weighted rank. Color identifies the SSc cohort. For each cohort–compound pair, incoming ribbon width is proportional to the sum of positive gene-set terms. Outgoing ribbons represent the three largest positive terms and the pooled remainder for that pair. The weighted scores used for ranking incorporate positive and negative terms (Equation 3).

